# Telomere dysfunction in drug resistant glioblastoma can be therapeutically targeted with the nuclear import-export inhibitor Selinexor

**DOI:** 10.64898/2026.11.29.768901

**Authors:** Derek Sisbarro, Zachary Stephens, Xiao Song, Xiaozhou Yu, Runxin Wu, Maya Walker, Qiu He, Katy McCortney, Priya Kumthekar, Pouya Jamshidi, Andrew Dhawan, Bo Hu, Jean-Pierre Kocher, Shi-Yuan Cheng, Deanna Tiek

## Abstract

**Background:** Glioblastoma (GBM), a deadly cancer where the standard of care treatment includes the O-6methyl-guanine-targeted chemotherapy – temozolomide (TMZ). In TMZ-treated GBM, gross nuclear and chromosomal abnormalities are observed. To protect chromosomes, the shelterin complex binds G-quadruplexes (G4s), guanine-rich structures in telomeres. Disrupted shelterin binding causes telomere crisis, nuclear envelope rupturing, and the DNA damage phenomenon chromothripsis (CT).

**Methods:** We performed PacBio HiFi sequencing, immunofluorescence, and cell-proliferation assays in patient-derived TMZ-sensitive (-S) and -resistant (-R) GBM cell lines for in vitro mechanistic studies. We also used Selinexor-treated GBM patient samples to determine the clinical efficacy of targeting a nuclear export protein in combination with TMZ in a real-world setting.

**Results:** TMZ-resistant GBM cells display shortened telomeres, and the canonical CT markers of nuclear envelope rupturing and protein mislocalization in vitro. We show that TMZ disrupts shelterin binding and increases both nuclear envelope rupturing and CT. In TMZ-treated GBM, this increases reliance on nuclear import-export machinery, making TMZ-resistant cells more sensitive to the nuclear export protein (XPO1) inhibitor KPT-330 (Selinexor).CT-positive TMZ-R GBM cells also exhibit significantly increased sensitivity to KPT-330, as compared with TMZ-S GBM cells, and that G-targeted chemotherapies specifically increases KPT-330 sensitivity. Finally, we observe that Selinexor-treated GBM patients with higher baseline CT markers survived longer post-Selinexor treatment.

**Conclusions:** Our data show that G-targeted chemotherapy increases chromothripsis alongside nuclear envelope rupturing and protein mislocalization. These changes impact telomere integrity, increasing dependence on import/export machinery and increased sensitivity to Selinexor in vitro and in clinic treatment.

**Key points:**

- TMZ-induced G4 changes in telomeres induce chromothripsis followed by XPO1 protein mislocalization
- Disrupting shelterin-G4 binding sensitizes TMZ-R GBM cells to KPT-330
- KPT-330 – clinically Selinexor – targets chromothripsis positive TMZ-R GBM cells

**Importance of the Study:** There have been no major changes to the standard of care for primary glioblastoma (GBM) treatment since the combination of temozolomide (TMZ) with radiotherapy in 2005 with the Stupp protocol, and there remain no effective treatment options for recurrent GBM to date. Here we utilized PacBio HiFi sequencing and flow cytometry to show TMZ has significant effects on telomere integrity and structure in TMZ resistant (TMZ-R) GBM. We then sought to take advantage of the TMZ-induced telomere damage and upregulation of nuclear import/export machinery in TMZ-R cells with an FDA-approved blood-brain penetrant nuclear export/import protein (XPO1) inhibitor – KPT-330 (Selinexor). We found that KPT-330 preferentially targets TMZ-resistant GBM models and prolonged patient overall survival clinically in the GBM trial XPORT-GBM-029. Our results indicate that targeting nuclear import/export machinery may have promise in treating recurrent TMZ-R GBM, providing new avenues for translational research.

## Introduction

Glioblastoma (GBM) is the most aggressive primary brain cancer with a median overall survival (OS) of ∼15-21 months and an abysmal 5-year survival rate of ∼5%.^1,2^ Temozolomide (TMZ) is an FDA-approved standard of care drug for GBM, given in combination with maximal surgical resection and radiation.^3^ GBM displaying TMZ resistance is both universal and uniformly fatal, with no effective treatment options.^4^ TMZ operates by preferentially targeting guanine nucleotides, important building blocks for DNA secondary structures, adding methyl adducts which result in DNA damage.^5,6^ Because TMZ is guanine-targeting, G-rich regions like G-quadruplexes (G4s) are especially susceptible to its effects.^7^ G4s are characterized by prism-like structures consisting of planar arrangements of 4 guanine nucleotides and have been shown to be involved in a wide range of cellular phenomena, from transcription and translation to genomic instability.^8^

In mammalian cells, G4s are especially abundant in telomeres, protective DNA caps at the end of chromosomes that preserve genome stability during replication and act as a molecular timer.^9,10^ During cell division, telomeres progressively shorten until they reach a critical length, at which point cells undergo senescence or apoptosis.^9^ Telomeres are characterized by G-rich sequence (TTAGGG) repeats, which serve to protect chromosomes from end-to-end fusion.^11^ Importantly, these repeats are recognized by a complex composed of six distinct proteins – TRF1, TRF2, POT1, TIN2, TPP1, and Rap1 - which make up the shelterin complex.^10^ Two of these proteins, TRF1 and TRF2, recognize and bind the DNA repeats, while TRF2 and another protein, POT1, protect the chromosomes from damage by suppressing DNA damage signaling.^12^

In cells that the shelterin complex is unable to bind G4s, DNA damage response would be triggered, including those initiated by the ATM and ATR kinases.^12,13^ This response leads to subsequent telomere crisis, an event shown to cause chromothripsis, a catastrophic shattering of chromosomes followed by a random restitching of fragments.^14^ During this process, nuclear envelope rupture and dissolution occurs, a liability which has been previously targeted with the nuclear import-export inhibitor Selinexor (KPT-330) in multiple myeloma and endometrial cancers.^15–17^ Significantly, Selinexor in combination with TMZ is being evaluated as a treatment strategy for recurrent GBM in Phase I and II clinical trials.^18^

In this study, we investigate how TMZ alters telomere structures in GBM resulting in chromothripsis. We then exploited these changes with the nuclear export inhibitor Selinexor (KPT-330) to selectively eliminate chromothripsis-positive cells. Lastly, we examined disruption of shelterin-G4 binding as a mechanistic basis for KPT-330 efficacy, establishing an avenue for future therapeutic gain in recurrent GBM with CT as a potential biomarker. Finally, we investigated if KPT-330 selectively eliminates CT-positive cells, where we found patient outcomes treated with Selinexor (XPORT-GBM-209; NCT04421378) to correlate with CT-positive cells, establishing a potential venue for therapeutic treatment of CT-positive recurrent GBM.

## Methods

### Cell lines and culturing

GBM, T98G, and U87 cells were purchased from the ATCC. Patient derived TMZ-sensitive 42MGBA (42WT) and the acquired TMZ-resistant 42R cell line variant were developed and previously characterized.^19^ All cells tested negative for *Mycoplasma* contamination and were maintained in a humidified incubator with 95% air:5% carbon dioxide. All cell lines were fingerprinted to verify their authenticity using the PowerPlex 16 HS System (Promega, USA). All cell lines were grown in Dulbecco’s modified Eagle’s medium (DMEM; high glucose, Thermo Fisher Scientific, #11965092) with 10% fetal bovine serum (FBS).

#### In vitro cell growth assays

Cells lines were seeded in 96-well plates at density of 1,000 (TMZ-R) or 2,000 (TMZ-S) cells per well, with 4 replicates per treatment group. Cell viability was measured using CellTiter-Glo Luminescent Cell Viability Assay Kit (Promega) at designated timepoints according to the manufacturer’s instructions. Crystal violet assays were utilized. On day one, one plate was stained with crystal violet (Sigma, C0775). For staining, plates were rinsed one time with 1X phosphate-buffered saline (PBS) to remove excess cellular debris. Afterwards, 100 µL of 3.2% PFA was added to each well and incubated at room temperature for 5 min followed by three washes in 1X PBS. Then, 200 µL of 0.5% crystal violet in 25% methanol was added to each well and incubated at 4 C for 10 min. The stain was removed and the plate was rinsed 4–6 times with diH_2_O to remove excess stain. The plates were air-dried at room temperature overnight. Luminescence was measured using a SpectraMax M3 Multi-Mode Microplate Reader (Molecular Devices) and normalized to the luminescent readings at day zero or DMSO control.

### Immunofluorescent assays

Cells were seeded at a density of 2.5x to 3x 10^5^ cells onto 18-mm-diameter #1.5 round coverslips (VWR, #101413-518) in 12-well dishes (day one). They were allowed to attach overnight and then treated with designated compounds for denoted times. Afterwards, the media was removed, and cells were washed three times with PBS and then fixed and permeabilized in 3.2% paraformaldehyde (PFA) with 0.2% Triton X-100 in PBS for 5 min at room temperature. Three washes were performed with PBS in the 12-well plate, and then coverslips were inverted onto 120 μL of a primary antibody in the antibody block (0.1% gelatin with 10% normal donkey serum in distilled H_2_O) on strips of parafilm and incubated for 1 hr. Coverslips were incubated with an anti-EWSR1 antibody (Abcam ab133288) diluted at 1:1000 and either an anti-TEM1 antibody at 1:250 (ProteinTech; 60170-1-Ig, mouse) or an anti-VRK2 antibody at 1:250 (Thermo Fisher; H00007444-M01, mouse). After incubation with the indicated primary antibodies, coverslips were washed three times with PBS. Then, coverslips were inverted onto 100 μL of antibody block with corresponding secondary antibodies (Alexa Fluor 488 anti-mouse; 1:200; Life Technologies, #A11029; Alexa Fluor 594 anti-rabbit; 1:200; Life Technologies, #A11037) and 4′,6-diamidino-2-phenylindole (DAPI) (DNA, 1:500 dilution) for 20 min in the dark. Coverslips were again washed three times with PBS, then gently dipped four times into molecular biology-grade water before inversion onto one drop of Fluoro-Gel (with N-tris(hydroxymethyl) methyl-2-aminoethanesulfonic acid buffer, Electron Microscopy Sciences, #17985-30), and then allowed to air dry in the dark for at least 10 min. Slides were stored at 4°C until image collection on an Olympus BX-53 microscope equipped with a DP72 digital camera.

### Telomere probe staining

Cells were seeded in 10 cm plates at 2x10^6^ and allowed to attach overnight. The following day, the Dako Telomere PNA Kit/FITC for Flow Cytometry (Code K5327) was used per kit instructions. Briefly, on day one, cells were collected, and the Hybridization Solution was added along with the Telomere PNA Probe/FITC and vortexed. Negative controls did not receive the Telomere PNA Probe/FITC. Cells were then denatured at 82°C for 10 min, vortexed, and then placed in a box at room temperature overnight. The following day, cells were washed, warmed to 40°C, vortexed, centrifuged and washed with provided Wash Solution for two rounds. Finally, cells were then stained with the DNA staining solution, vortexed, and then stained for 2 to 3 hr at 4°C in a dark box. Cells were run on a Symphony A3 to determine fluorescent signal and analyzed via Floreada.io.

### Western blotting

Cells were lysed in RIPA buffer for protein extractions and separated by a 4-12% gradient gel (NP0321BOX). It was then transferred onto a nitrocellulose membrane (Invitrogen, IB23001) with the iBlot2 and probed with indicated antibodies against PARP (1:1000; Cell Signaling Technology 9532), LaminB2 (1:1000; Cell Signaling Technology 12255), phospho-Histone H3 (phospho-Histone H3, pHis3, Cell Signaling Technology 9701), β-tubulin (1:5000; Sigma Aldrich, T7816). Proteins were detected with horseradish peroxidase-conjugated secondary antibodies (1:5000, GE Healthcare Life Sciences) and enhanced with chemiluminescent detection (Promega W4028, W2018) and imaged in a dark room. and signals were generated using enhanced chemiluminescence (ECL) (Amersham Bioscience, RPN2109) and captured with an iBright CL1500 Western Blot Imaging System (ThermoFisher).

### Metaphase spreads

Metaphase and interphase slide preparation was done using a standard protocol as per the AGT Cytogenetics Laboratory Manual – 4^th^ edition (Wiley-Blackwell, 2017). For metaphase chromosomal copy number determination, chromosomes were stained with 4’,6-diamino-2-phenylindole (DAPI).

### Nuclear size calculation

Cells were seeded onto coverslips and then treated with DMSO, 5 µM KPT-330 (KPT), or 5 µM KPT-330 + 100 µM TMZ for 72 hr. At endpoint, cells were fixed with 3.2% Paraformaldehyde (PFA) and 0.2% Triton-X 100 in PBS for 10 min at room temperature. Coverslips were washed 3X with PBS and then inverted onto a 120 µL drop of DAPI (1:500) in antibody block (0.1% gelatin with 10% normal donkey serum in distilled H_2_O) for 20 min at room temperature. Coverslips were then washed again in PBS 3X and fixed in the mounting media Fluoro-Gel (with N-tris(hydroxymethyl)methyl-2-aminoethanesulfonic acid buffer, Electron Microscopy Sciences, #17985-30) and allowed to air dry overnight at room temperature. Images were then captured on an Olympus BX-53 microscope with a DP72 digital camera; five fields per condition. Images were imported into FIJI where nuclear area and circularity were quantified via the ROI area plug-in for all five fields of each treatment point. Area and circularity calculations were then graphed using Prism (GraphPad Prism 10) to determine nuclear shape and size changes.

### TRF2 overexpression analyses

Cells were seeded at 1.0 x 10^5^ cells per well in a 6-well plate. After attachment, the next day, cells were transfected with *Trans*IT-X2 (MIR 6000) according to the manufacturer’s protocol in Opti-MEM (ThermoFisher; 31985070). Briefly, *Trans*IT-X2 was warmed to room temperature and gently vortexed. 2 mL of Opti-MEM was added to each 6-well. In a separate 1.5 eppendorf tube, 500 uL of Opti-MEM was added, then 2.5 ug of plasmid DNA (pLPC TRF2 was a gift from Titia de Lange; Addgene plasmid #18002; http://n2t.net/addgene:18002; RRID:Addgene_18002. pLPC TRF2 deltaB was a gift from Titia de Lange; Addgene plasmid #18006; http://n2t.net/addgene:18006; RRID:Addgene_18006) with 7.5 µL of *Trans*IT-X2 and allowed to incubate at room temperature for 30 min in the dark. After 30 min incubation, the *Trans*IT-X2, DNA, Opti-MEM mixture was added dropwise onto the cells for 6 hr to overnight. The following day, media was changed to complete medium and treatment or lysis was performed for each experiment.

### Immunohistochemistry (IHC) analysis

Sequential new and recurrent glioblastoma patient tissue samples from the XPORT-GBM-029 Selinexor trial (NCT04421378) at Northwestern University Memorial Hospital were stained using an anti-LaminB2 antibody (1:1000; Cell Signaling Technology 12255). Four-micrometer thick sections of formalin-fixed paraffin-embedded (FFPE) tissue on charged slides were baked in the oven before being deparaffinized and re-hydrated. Antigen retrieval was performed using a pH 6.0 retrieval buffer (Biocare Reveal) at 110°C for 10 min in a decloaking chamber. Slides were then cooled to room temperature and washed in TBS before neutralizing endogenous peroxidase (Biocare Peroxidase 1). Slides were then treated with a serum-free casein background block (Biocare Background Sniper) before pre-incubation in a 10% goat serum block for 60 min. Primary antibody was then added to the slides for overnight incubation at 4°C. After incubation, slides were washed well with TBS-T before incubating in HRP polymer (Biocare MACH 4 Universal HRP Polymer). Finally, reaction products were visualized with DAB (Biocare Betazoid DAB Chromogen Kit). Slides were then counterstained with hematoxylin, dehydrated and mounted with xylene-based mounting media. Slides were stored at 4°C until image collection at the final magnification of 200 X and 600 X by using an Olympus BX-53 microscope equipped with a DP72 camera.

### HiFi sequencing

Libraries were prepared using the SMRTbell prep kit 3.0 according to the manufacturer’s instructions (PN 102-166-600 REV02 MAR 2023, Pacific Biosciences, CA). The Megaruptor 3 (Diagenode, NJ) was used to shear about 3 µg of gDNA to a target size of 15-20 kb. The Blue Pippin system (Sage Science, MA) was used next to further size select fragment to a size >12 kb. Library size distributions were confirmed on the Femto Pulse System (Agilent, CA) before being sequenced on the Revio Platform with the sequencing kit chemistry (REF: 102-587-400, PacBio). Each sample was sequenced for 24h on a 25M Revio SMRT Cell (REF: 102-202-200, PacBio). The sequencing results were processed using Telogator2 to compute allele specific telomere lengths.^20^

## Results

### Temozolomide induces telomere dysfunction and chromothripsis in GBM cells

Temozolomide (TMZ), the standard of care chemotherapeutic drug for GBM, creates guanine methyl adducts, destabilizing G-quadruplex (G4) structures^19^ (**Figure 1A**). To determine the impact of TMZ-induced mutations on G4 rich regions, including telomeres, we performed metaphase spreads to visualize chromosomes in GBM cells undergoing division. We compared chromosome structure between patient-derived 42MGBA-WT (TMZ-sensitive; 42WT) and 42MGBA-TMZR (acquired TMZ resistance; 42R) GBM cell lines^21^ and observed distinct sister chromatid structures in 42WT metaphase spreads, while 42R chromosome structures were observed to be more fragmented^21^ (**Figure 1B**). Importantly, we also observed potential telomeric fusion, prompting usage of two orthogonal gold-standard techniques—PacBio HiFi sequencing and flow cytometry—to assess telomere length and mutation distribution (**Figure 1G**). PacBio long-read technology was instrumental in determining telomeric integrity as it can sequence GC-rich telomeres, which are normally poorly captured by other techniques.^22^ We found that TMZ-R T98G cells had the shortest telomeres across each chromosome, agnostic to P and Q arms or chromosome size, followed by 42WT cells treated with 72-hr TMZ, then untreated 42WT cells which had the longest telomeres (**Figure 1C**). Telomeres progressively shortened with increased TMZ exposure until they reached critically short lengths near the subtelomere boundary,^20^ suggesting a lack of telomere protection by the shelterin complex^10^ (**Supplementary Figure 1A**). Previous work has shown that mutating the shelterin complex interferes with its ability to bind telomeres, resulting in telomere dysfunction and subsequent chromothripsis.^14,23^ Similarly, because TMZ alters telomere DNA structure, this data suggests that it would compromise the binding sites of shelterin to their telomeric repeats of TTAGGG, inducing dysfunction and chromothripsis.

**Figure 1.**
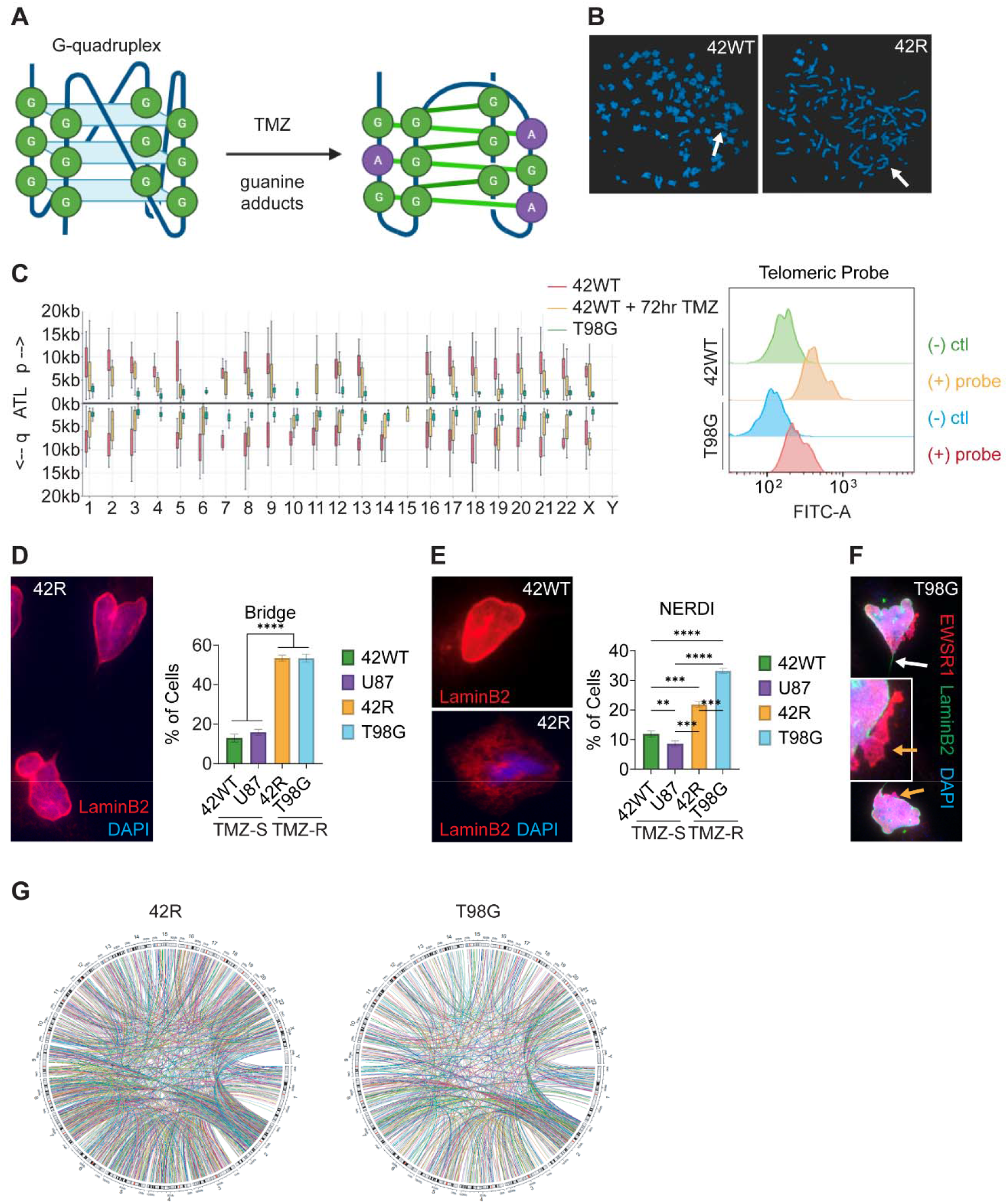
Temozolomide increases chromothripsis occurrence in GBM cells through degradation of telomeres. (**A**) Graphical depiction of G4 structure changes with TMZ treatment. Figure created with BioRender. (**B**) Metaphase spread of 42WT and 42R lines with chromosomal (DAPI) staining. (**C**) Long-read PacBio HiFi sequencing of telomeres from 42WT, 42WT treated with 200 µM TMZ for 72 hr, and T98G cells. (**D**) Immunofluorescence (IF) of 42R cells with LaminB2 and nuclear (DAPI) staining. Bar graph on the right, quantification of chromatin bridge formation in 42WT, U87, 42R, and T98G lines. (**E**) IF of 42WT and 42R cells with LaminB2 and nuclear (DAPI) staining. Bar graph on the right, quantification of NERDI in 42WT, U87, 42R, and T98G lines. (**F**) IF of T98G cells with EWSR1, LaminB2, and nuclear (DAPI) staining. EWSR1 leakage from cytoplasm. (**G**) Circos plots illustrating genome-wide chromothripsis in 42R and T98G cells with whole genome sequencing. Colored lines delineate chromosomal rearrangements and mutation-associated interactions. \*\**P* < 0.001, \*\*\**P* < 0.0005, and \*\*\*\**P* < 0.0001.

To determine the functional relationship between TMZ treatment and chromothripsis, we utilized previously characterized markers of chromothripsis: chromatin bridge formation and nuclear envelope rupture during interphase (NERDI).^14^ Bridges were visualized by detecting LaminB2 filament formation between cells, and NERDI was visualized through LaminB2 disassembly from the nuclear envelope. We found that two TMZ-R lines (42R, T98G) had significantly increased CT markers of bridge formation and NERDI compared with two TMZ-S lines (42WT, U87) (**Figure 1D**, **E**, and **G**). For a specific example, we observed active NERDI in T98G cells where fractured LaminB2 filaments (white arrow) allowed for the leakage of the nuclear RNA binding protein EWSR1 into the cytoplasm (orange arrows)^24^ (**Figure 1F**). Together, these data show that TMZ resistance is associated with chromothripsis and suggest that cellular reorganization may be targetable in chromothripsis-positive TMZ-resistant GBM cells.

### Chromothripsis increases the sensitivity of GBM cells to KPT-330

Given the widespread nuclear protein mislocalization observed in TMZ-R cells, we hypothesized that these cells may become increasingly reliant on nuclear transport machinery to preserve cellular functions. Nuclear import-export proteins are essential in regulating localization for many macromolecules and have been increasingly targeted as cancer therapeutics.^25^ Exportin 1 (XPO1) exports a range of proteins and RNAs from the nucleus to the cytoplasm,^26^ and is markedly overexpressed in a variety of cancers, including GBM (**Figure 2A** and **Supplementary Figure 2A-C**). Interestingly, high XPO1 expression is associated with decreased survival in primary gliomas, a decrease even more pronounced in recurrent gliomas (**Figure 2B** and **Supplementary Figure 2A**). This significant decrease in survival recurrent gliomas is specific to XPO1 and not observed with other exportins (**Supplementary Figure 2D** and **Supplementary Figure 3A**-**D**), making XPO1 an attractive target in treating TMZ-R GBM. For this reason, we chose Selinexor (KPT-330), an FDA-approved selective inhibitor of XPO1 that is currently used for treating multiple myeloma^15,27^ (**Figure 2C**). KPT-330 treatment in TMZ-R GBM cell lines (42R, T98G) resulted in a significant decrease in cell proliferation compared to the TMZ-S GBM line 42WT. Increased dosages lead to an even further decrease in proliferation (**Figure 2D**). Our results suggest that KPT-330 could be used as a therapeutic agent to inhibit the proliferation of CT-positive TMZ-R GBM.

**Figure 2.**
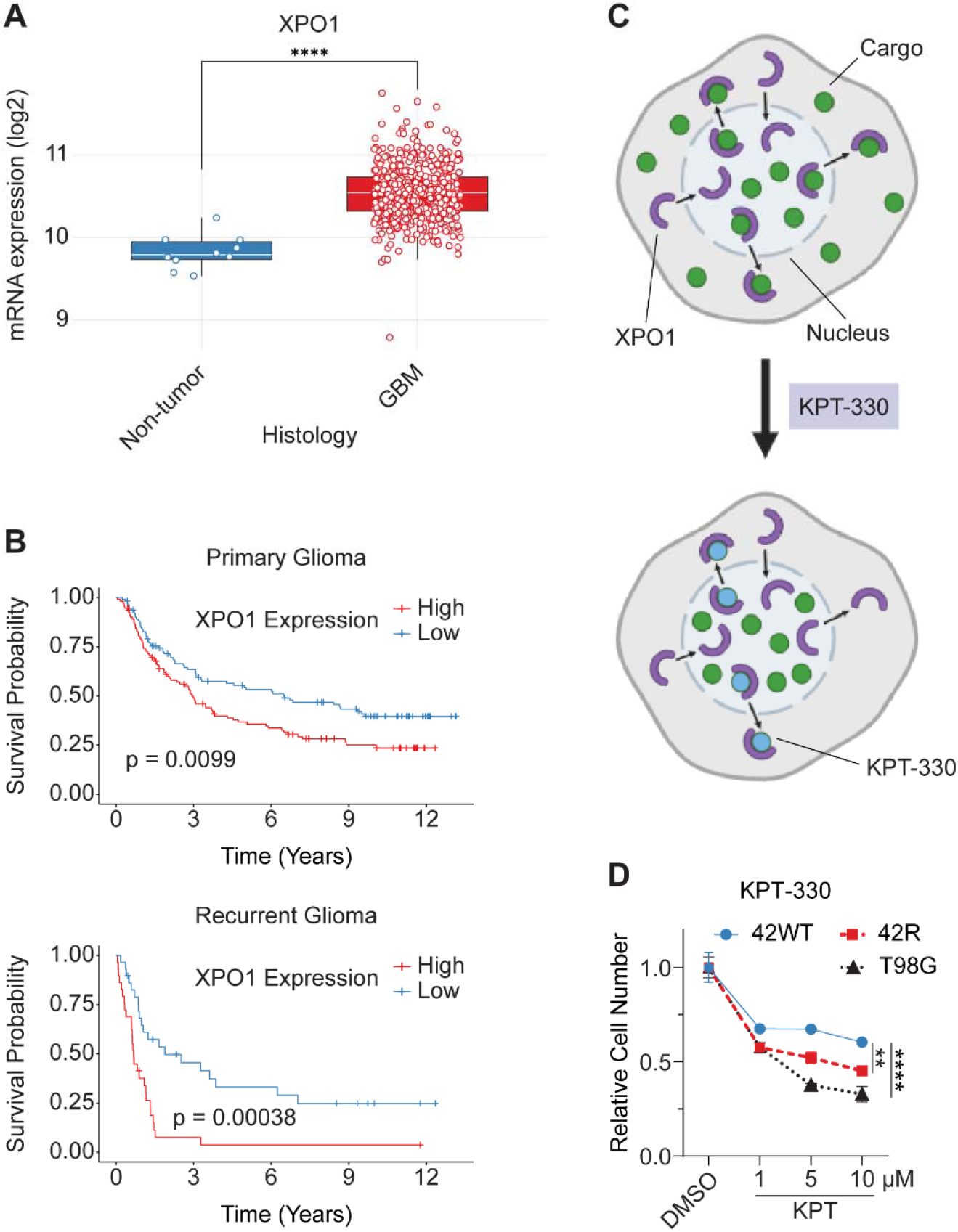
XPO1 is upregulated in GBM cells and can be targeted with the XPO1 inhibitor KPT-330. (**A**) mRNA expression of XPO1 in non-tumor versus GBM cells from the TCGA dataset, t-test. (**B**) Kaplan-Meier plots for primary and recurrent glioma delineated on XPO1 expression from the CGGA dataset.^53^ (**C**) Visual representation of the mechanism of action of KPT-330 inhibiting XPO1. Figure created with BioRender. (**D**) Crystal violet assay for cell growth of 42WT, 42R, and T98G cells treated for 24 hr with DMSO (control), or KPT-330 at 1 µM (KPT 1), 5 µM (KPT 5), and 10 µM (KPT 10); one-way ANOVA. \*\**P* < 0.001 and \*\*\*\**P* < 0.0001.

### KPT-330 targets chromothripsis-positive TMZ-resistant GBM cells

Given the increased efficacy of KPT-330 in reducing cell proliferation in TMZ-R GBM cell lines compared to a TMZ-S line (**Figure 2D**), we sought to determine the mechanism of cell death. We found that treatment with KPT-330 did not substantially affect PARP cleavage in the TMZ-S line (42WT), however both TMZ-R lines (42R, T98G) showed a robust increase in cleaved PARP, an indicator for apoptosis.^28^ TMZ-resistant lines had a greater drop off in phosphor-Histone H3 (p-His3) expression, indicating more disruption of cell-cycle signaling^29^ (**Figure 3A**). Furthermore, in TMZ-R T98G cells, there was a decrease in both chromatin bridge and NERDI occurrence—markers of chromothripsis—after treatment with KPT-330, suggesting KPT-330 is targeting chromothripsis-positive cells (**Figure 3B**). We also observed that in TMZ-R 42R cells, nuclei displayed a multi-lobed nuclear phenotype without treatment (similar to **Figure 1D**), while the addition of KPT-330 alone or with TMZ caused nuclei to appear more uniform in shape (**Figure 3C**). This observation was validated with quantification of nuclear shape and size, as treatment with KPT-330 significantly enhanced nuclear circularity and area (**Figure 3D**). Together, these results support a model in which KPT-330 targets chromothripsis-positive cells with irregular multi-lobed nuclear morphology, highlighting its therapeutic potential following TMZ treatment in GBM.

**Figure 3.**
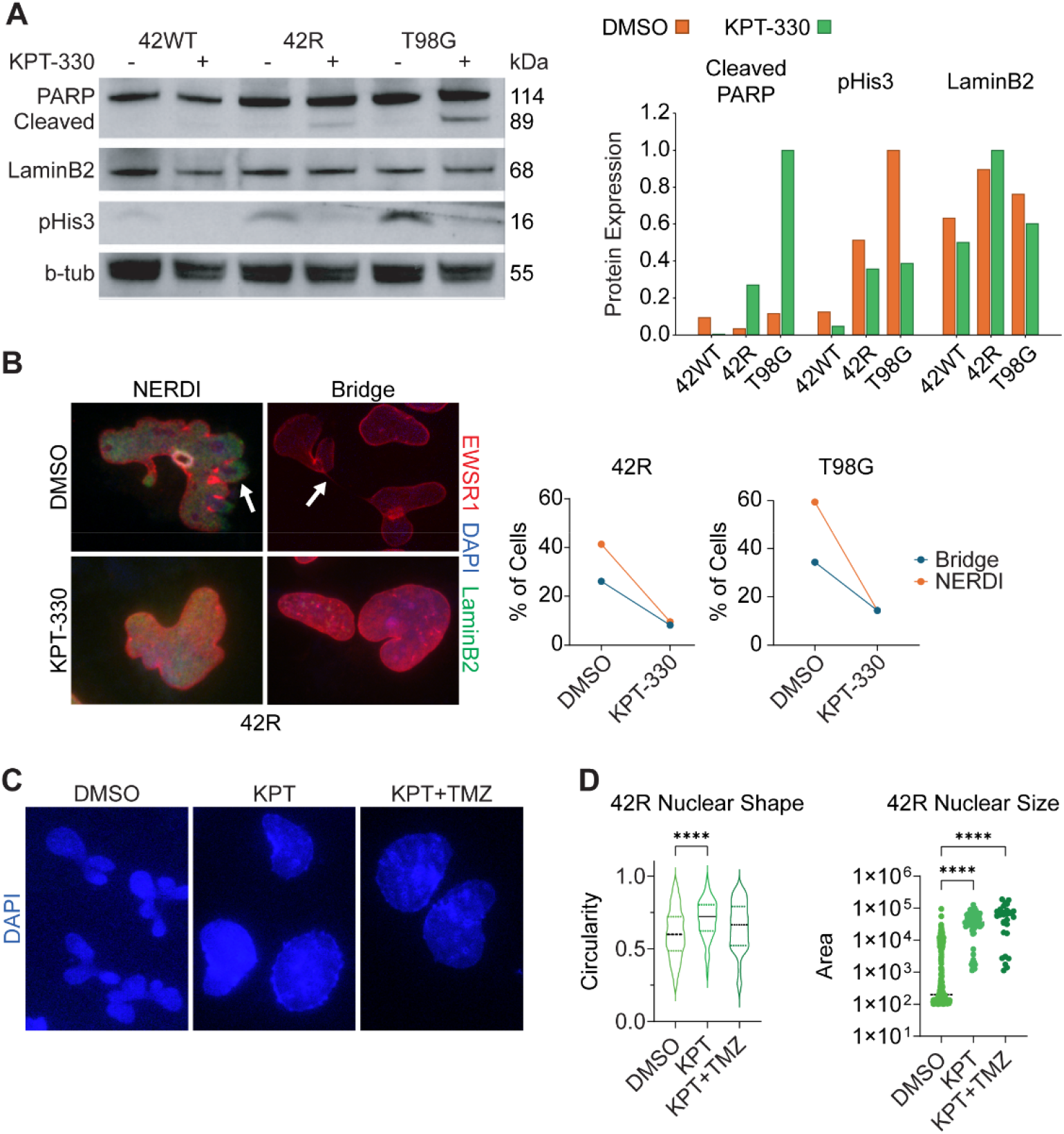
XPO1 induces apoptosis and reduces the proportion of chromothripsis-positive cells in TMZ-resistant (-R) lines. (**A**) Western blot of PARP, cleaved PARP, LaminB2, and 3-pHis (pHis3) expression in TMZ-R (42WT) and TMZ-S (42R, T98G) cell lines with and without treatment for 72 hr with 5 µM KPT-330. Bar graphs on the right, quantification of protein expression in each cell line. (**B**) NERDI and chromatin bridge quantification in 42R and T98G cells treated for 72 hr with DMSO (control) or KPT-330 at 5 µM (KPT-330). (**C**) IF of 42 R cells treated for 72 hr with DMSO, 5 µM KPT-330 (KPT), or 5 µM KPT-330 and 100 µM TMZ (KPT+TMZ) with nuclear (DAPI) staining. (**D**) Quantification of nucleus circularity and area in 42R cells treated for 72 hr with DMSO, 5 µM KPT-330 (KPT), or 5 µM KPT-330 and 100 µM TMZ (KPT+TMZ); one-way ANOVA. \*\**P* < 0.001 and \*\*\*\**P* < 0.0001.

### Disruption of shelterin and G4 binding induces cell death

Considering how KPT-330 targeted TMZ-R chromothripsis-positive cells in GBM, we investigated whether KPT-330 efficacy was contingent upon TMZ-induced O^6^-methyl Guanine adducts inducing CT and affecting shelterin-G4 interaction. To test this, we treated cells with a panel of DNA damaging agents that had different mechanisms of action. Like TMZ, N-methyl-N’-nitro-N-nitrosoguanidine (MNNG) targets G4s through guanine methylation, while CCNU acts through alkylation.^30,31^ Cisplatin and PARPi, two commonly used chemotherapy drugs for treating cancers, also induce DNA damage but instead do so through intrastrand crosslink creation and PARP inhibition, respectively^32,33^ (**Figure 4A**). Despite these mechanistic similarities, the combination of TMZ and KPT-330 was the most effective in TMZ-resistant lines. MNNG and Cisplatin with KPT-330 also showed efficacy in TMZ-R lines, but unlike TMZ, combining them with KPT-330 did not substantially improve their toxicity effects compared to either agent alone (**Figure 4B**). Next, we wanted to determine if the efficacy of KPT-330 relied on the alteration of G4s by TMZ. To accomplish this, we used the G4-stabilizing drug TMPyP4^34^ (**Figure 4C**), aiming to partially restore the G4-shelterin binding, hence reducing chromothripsis and KPT-330 efficacy. In TMZ-S 42WT cells, growth rates were similar between KPT-330 treatment alone and in combination with TMPyP4, which is expected as cells have not been exposed to TMZ. TMZ-R T98G cells also did not have a significant difference between the two treatments, although the growth difference was larger than in 42WT cells. However, addition of TMPyP4 to KPT-330 treatment in 42R cells significantly protected cells from KPT-330-induced death (**Figure 4D**). While most drugs that have growth inhibitory effects show synergism when combined, we observed an antagonism with TMPyP4 and KPT-330 treatment, suggesting these two drugs had opposing mechanisms of action congruent with our hypothesis. This suggests that KPT-330 efficacy is likely contingent upon disrupting shelterin-G4 binding, in this case altering G4s with TMZ. To further test this notion, we employed an orthogonal method of altering shelterin by mutating TRF2, a key component of the shelterin complex.^35^ In normal human astrocyte (NHA) cells with an exogenously expressed TRF2 mutant or an empty vector (EV) control, treatment of NHA-TRF2 mutant cells with KPT-330 substantially reduced cell growth compared to treatment of NHA-EV cells with KPT-330 (**Figure 4E**). In TMZ-treated GBM cells, TRF2 proteins also lose their punctate localization, further confirming the drug’s damaging effects on shelterin-G4 binding (**Figure 4F**). Overall, these results suggest altering either shelterin, with a TRF2 mutation, or G4s, with chemotherapy, inhibits their binding and ability to protect telomere from chromothripsis - sensitizing TMZ-R GBM cells to KPT-330.

**Figure 4.**
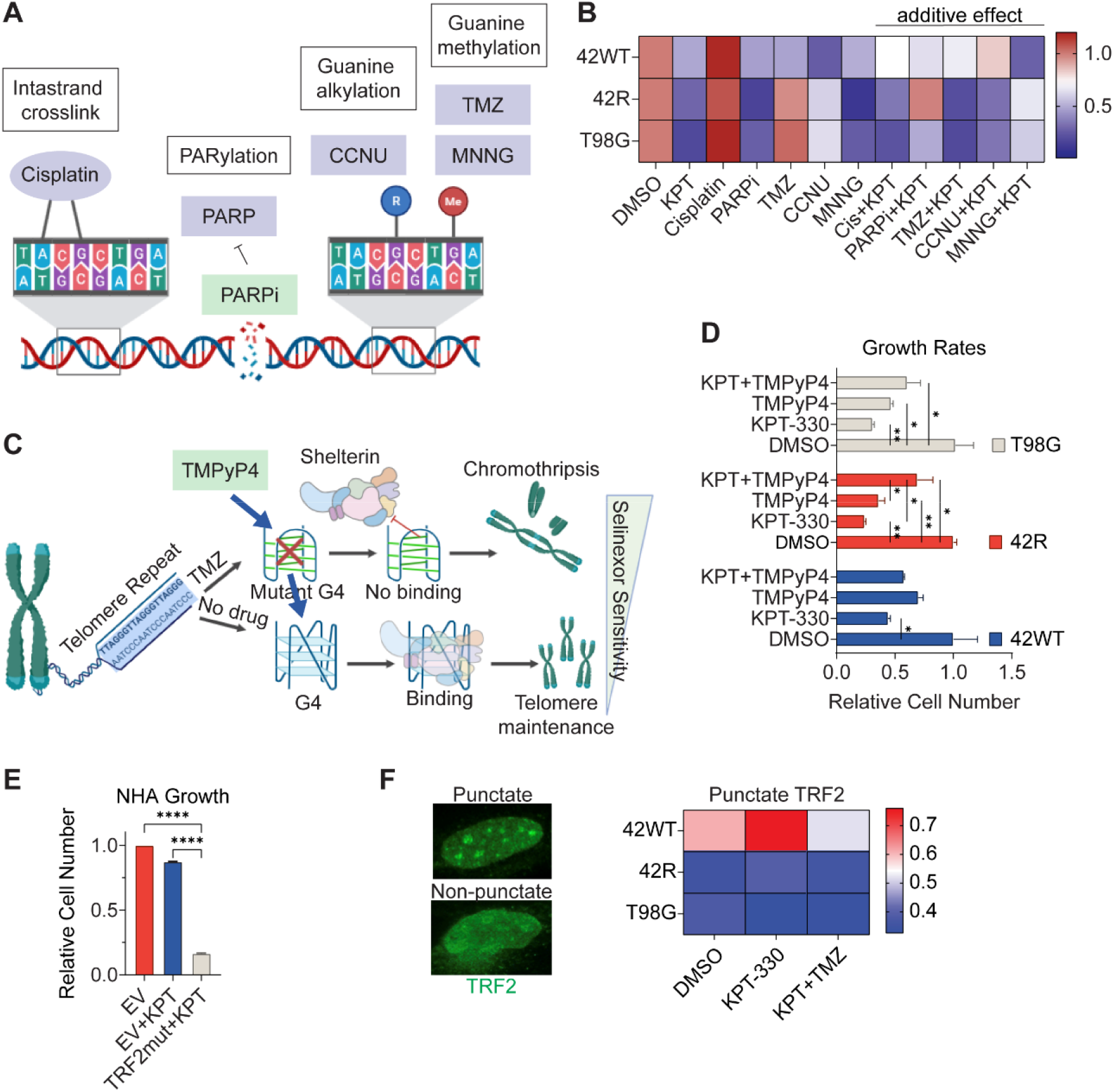
Shelterin complex mutation and drug-induced DNA damage sensitizes GBM cells to KPT-330. (**A**) Graphical depiction of a selection of DNA-damaging drug mechanisms. Figure created with BioRender. (**B**) Cell titer glo/Crystal violet assay in 42WT, 42R, and T98G cell lines treated with DMSO (control), 5 µM KPT-330 (KPT), 50 µM Cisplatin, 1 µM PARPi (niraparib), 100 µM TMZ, 100 µM CCNU, 100 µM MNNG, Cisplatin and KPT-330 (Cis+KPT), PARPi and KPT-330 (PARPi+KPT), TMZ, and KPT-330 (TMZ+KPT), CCNU, and KPT-330 (CCNU+KPT), or MNNG and KPT-330 (MNNG+KPT) for 72 hrs. (**C**) Cartoon of TMPyP4 action on G4s. Figure created with BioRender. (**D**) Crystal violet assay for growth of 42WT, 42R, and T98G cells treated for 24 hr with DMSO (control), 5 µM KPT-330, 50 µM TMPyP4, or 5 µM KPT-330 and 50 µM TMPyP4 (KPT+TMPyP4). (**E**) Crystal violet assay for growth of NHA cells expressing an empty vector (EV) treated for 72 hr with (EV+KPT) or without 5 µM KPT-330 (EV), or NHA cells expressing mutant TRF2 with (TRF2mut+KPT) or without 5 µM KPT-330 (TRF2 mut). (**F**) Representative images of punctate versus non-punctate TRF2 staining in indicated GBM cells. Heatmap of crystal violet assay in denoted cell lines with treatment for 72 hr with DMSO, 5 µM KPT-330, or 5 µM KPT-330 and 100 µM TMZ (KPT+TMZ) below. \*\**P* < 0.001, \*\*\**P* < 0.0005, and \*\*\*\**P* < 0.0001.

### Selinexor treatment in human GBM

Finally, we sought to determine whether KPT-330 treatment would be beneficial in TMZ-resistant chromothripsis-positive GBM tumors. The clinically used drug for KPT-330 is Selinexor of which Northwestern University Memorial Hospital was a site for the GBM clinical trial XPORT-GBM-029 (IRB #STU00217713). Of the patients treated on the trial, three clinical GBM tumor samples had tissue available prior to and post Selinexor treatment (**Supplementary Figure 1B**). We performed immunohistochemistry (IHC) staining for LaminB2 on these samples to determine the abundance of the CT marker NERDI (as in Figure 1) pre and post Selinexor treatment. We observed an increase from 18% to 27% in the proportion of chromothripsis-positive cells after Selinexor treatment in Patient 2 (primary), where this patient had a shorter overall survival (OS) of 17 months – suggestive of a non-responder (**Figure 5B** and **D**). In a recurrent patient (Patient 3) we observed a decrease from 68% to 50% after Selinexor treatment, with a further decrease from 50% to 9% in the same patient post TMZ/RT after re-resection + Selinexor in their matched autopsy sample (**Figure 5C**). Patient 3 had an OS of 18 months, after recurrence which we would designate a responder where we also see a decrease of CT-postive cells post Selinexor + TMZ/RT treatment (**Figure 5D**). Another primary sample was taken from Patient 1 (primary alive), a patient treated concurrently with TMZ and Selinexor where we see 62% of the cells show CT+ markers (**Figure 5A**). Patient 1 was still alive at 47 months which doubles the median OS of GBM patients^4^ (**Figure 5D**). This falls in line with our hypothesis that high CT-positive cells will be more susceptible to Selinexor, where concurrent TMZ+Selinexor would have the best response. However, whether it is due to the combination of TMZ and Selinexor treatment or external factors remains unknown. Therefore, we propose Selinexor administration alongside TMZ as a treatment for primary or recurrent GBM treatment in the future with CT-positive cell abundance and change over time as a biomarker of response.

**Figure 5.**
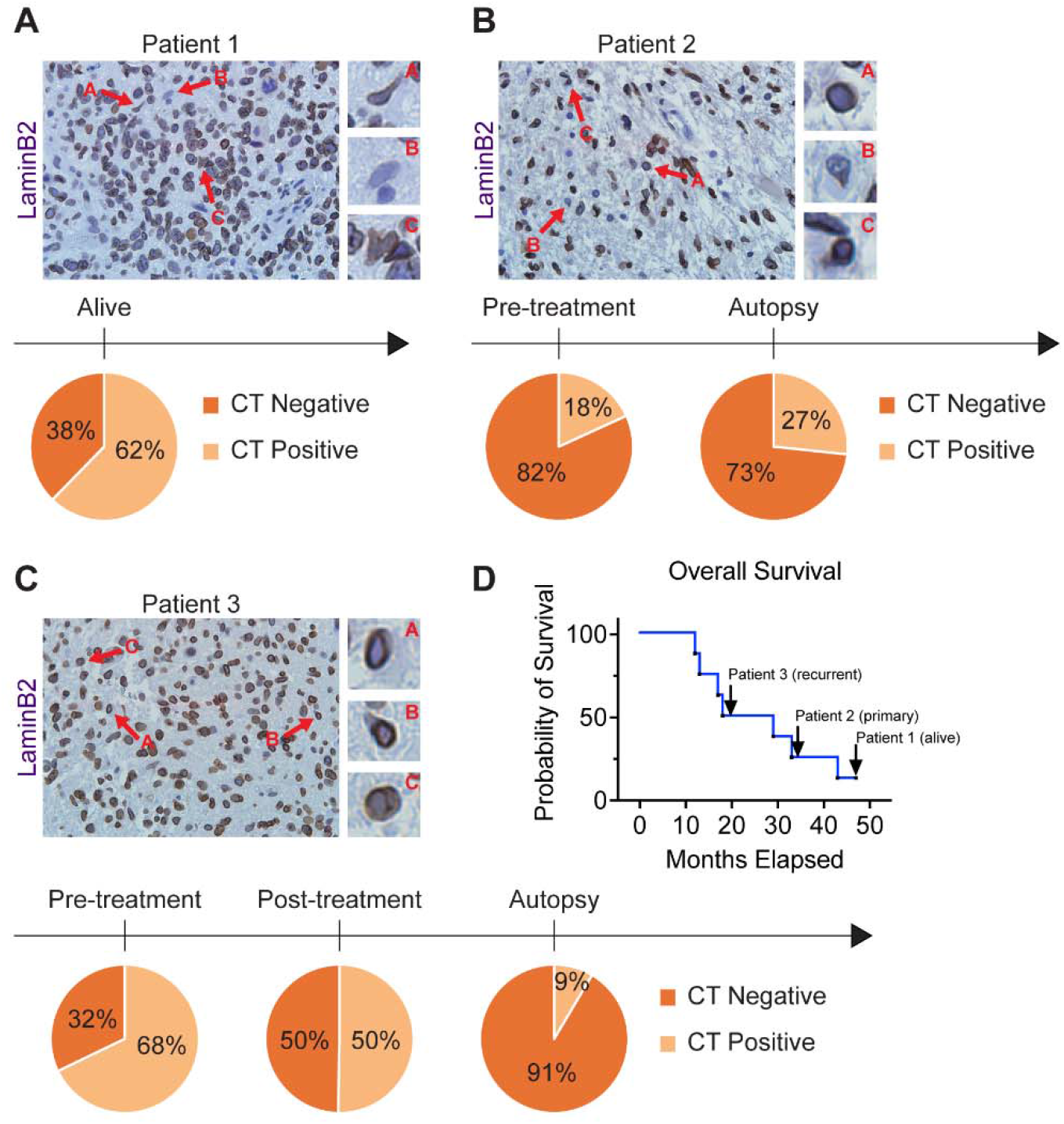
Administration of KPT-330 in patients decreases the proportion of chromothripsis-positive cells after TMZ-treatment in tissue samples. **(A)** IHC of Patient 1 treated concurrently with TMZ and KPT-330 with LaminB2 staining. Pie chart of chromothripsis-positive cell distribution at treatment timepoint below. **(B)** IHC of Patient 2 treated with KPT-330 with LaminB2 staining. Pie chart of chromothripsis-positive cell distribution pre- and post-treatment below. **(C)** IHC of Patient 3 treated with KPT-330 following initial TMZ treatment with LaminB2 staining. Pie chart of chromothripsis-positive cell distribution pre- and post-treatment and autopsy below. **(D)** Kaplan-Meier plots of primary alive, primary, and recurrent patients.

## Discussion

GBM remains the deadliest form of primary adult brain cancer, with no changes in standard of care since the introduction of the Stupp regimen of surgery, radiation, and TMZ two decades ago.^36^ As TMZ resistance remains a major barrier to treatment, we investigated TMZ-induced effects that may be therapeutic vulnerabilities.^37^ Here, we revealed that post-TMZ treatment GBM models show shortened telomeres, shelterin complex mislocalization, and chromothripsis. We then used canonical markers for chromothripsis to determine potential therapeutic avenues for TMZ-resistant patients that currently have no successful FDA-approved options.^14^

Characterizing chromothripsis is especially pertinent as GBM exhibits one of the highest frequencies of canonical chromothripsis among cancers.^38^ As we observed previously established chromothripsis markers -chromatin bridge formation and NERDI - to be prevalent in TMZ-resistant cell lines used in this study, we hypothesized that this may stem from the usage of TMZ, whose disruption of shelterin-G4 binding accelerates telomere shortening and induces chromothripsis.^14,19^ Notably, with protein mislocalization also being observed, a phenomenon previously linked to driving tumor development and invasiveness, cell transport machinery has emerged as a therapeutic target across many types of human cancers, including melanoma and prostate cancer.^16,39,40^

Nuclear export receptors like XPO1 are upregulated in a variety of cancers, including breast, pancreatic, and GBM.^41^ Here we further show that high XPO1 was associated with a significant survival decrease in the recurrent setting, where others have shown that this upregulation is associated with drug resistance and poor prognosis in several types of human cancers.^42,43^ This is due in part to the role of XPO1 in exporting the tumor suppressors FOXO, p27, and p53 out of the nucleus in breast cancer, pancreatic cancer, and GBM, respectively.^40,43^ We focused on KPT-330 which is a selective inhibitor of nuclear exporter XPO1,^44^ where our results revealed that KPT-330 was significantly more effective in killing TMZ-resistant cells than sensitive models. We further focused on the effects of Selinexor on the prevalence of identified chromothripsis markers. In TMZ-resistant (-R) GBM cells, treatment reduced the presence of chromothriptic cells and increased the apoptosis marker cleaved PARP.^28^ This is consistent with the correlation that, as TMZ-induced protein mislocalization increases, cells become increasingly dependent on transport machinery like XPO1 for survival. The pattern also persisted in the intrinsically TMZ-R T98G cells, demonstrating the efficacy of Selinexor in chromothripsis-positive cells regardless of prior exposure to TMZ,^45^ although whether the increased sensitivity was due to TMZ resistance-associated changes or the shortened telomeres characteristic of the TMZ-R T98G cells warrants further investigation.

To evaluate whether TMZ was the most effective DNA-damage inducer with our export inhibitor KPT-330, we tested several other DNA-damaging agents with varying mechanisms of action - Cisplatin, PARP inhibitor (PARPi, niraparib), Methylnitronitrosoguanidine (MNNG), and Lomustine (CCNU) - in combination with KPT-330.^30–33^ Cisplatin and PARPi both interfere with DNA repair mechanisms and ultimately induce apoptosis, the former doing so by crosslinking with purine bases on DNA, while the latter blocks PARP proteins from repairing single-strand DNA breaks via decreased PARylation.^32,46^ Cisplatin is predominantly used for treating carcinomas and lymphomas, while the newest blood brain barrier PARPi, niraparib, has shown some promise in treating GBM.^33^ MNNG and CCNU both alkylate guanines at the O6 position on DNA; CCNU is commonly given to recurrent GBM patients especially those with O6-methylguanine DNA methyltransferase methylation with limited efficacy.^30,31^ Ultimately, we found KPT-330 in combination with TMZ still remained the most effective treatment in TMZ-R cells, suggesting our mechanism of guanine targeting may induce a dependency on import/export inhibitors. We further focused on the relationship between G4s and shelterin, using TMPyP4, a ligand that inhibits telomerase function by binding to G4s, to partially restabilize G4 structures after TMZ-induced damage.^34,47^ Because partial G4 restoration reduced KPT-330 efficacy, we reasoned that the cellular sensitivity is dependent on the altered G4 state induced by TMZ. The antagonism shown between KPT-330 and TMPyP4 treatment suggests disruption of shelterin-G4 binding, in this case with TMZ, is necessary to induce chromothripsis and increase sensitivity to KPT-330. As a result, TRF2, a critical component of the shelterin complex that binds to DNA, loses its punctate localization in TMZ-R cells, as shelterin lacks a mediator to anchor it.^10^ This represents an orthogonal approach to the previously established chromothripsis model, in which TRF2 is mutated to prevent the shelterin complex from binding G4s.^35^ Our results showed that this alternative method of mutant TRF2 expression also enhanced KPT-330 efficacy in astrocytes, further reinforcing the critical role of shelterin-G4 binding on KPT-330 sensitivity. In addition to inducing telomere protection, it is also possible that the methyl adducts added to guanines by TMZ can produce double-stranded breaks, a phenomenon previously associated with chromothripsis.^48^ While not investigated here, a tertiary method to induce chromothripsis involves taxane mitotic inhibitors traditionally used to treat prostate cancer, although their use in GBM is limited by their lack of blood brain barrier penetrance.^49,50^

We next obtained patient tissue samples from the XPORT-GBM-029 clinical trial at Northwestern Memorial Hospital (n=8), a Phase 1/2 study of KPT-330 (clinically known as Selinexor) in combination with standard-of-care therapies in newly diagnosed and recurrent GBM. Patient 1 and 3 had over 60% CT-positive cells as well as a response to Selinexor treatment. Patient 2, which had 18% CT-positive cells, had the lowest OS of all three patients. Although only 3 patients had pre-Selinexor treatment samples available, the data trends toward chromothripsis-positive cells serving as a companion biomarker of on-target Selinexor activity. However, Selinexor is still being evaluated clinically and its toxicity in combination with TMZ remains to be seen. Selinexor has also been assessed in the Phase Ib/II STOMP study for multiple myeloma (MM) and is currently FDA-approved, in combination with dexamethasone, for the late-stage treatment of relapsed or refractory multiple myeloma (RRMM).^51^ MM patients frequently undergo intensive chemotherapy treatments prior to receiving Selinexor, a sequence that may mirror observations for GBM, where Selinexor appears more effective following exposure to the chemotherapeutic agent TMZ.^52^ Together, these observations raise the possibility that prior or concurrent chemotherapy exposure may increase tumor vulnerability to Selinexor.

In conclusion, this study exploits the relationship between the shelterin complex and G4s in maintaining telomere integrity in GBM to preferentially target chromothriptic TMZ-resistant cells with the XPO1 inhibitor KPT-330 (Selinexor). Our data further suggests that TMZ-induced chromothripsis may function as both a therapeutic avenue in combination with Selinexor as well as an on-target putative companion biomarker for treating TMZ-R GBM with Selinexor +/- TMZ. Overall, this study opens the door into investigating import/export inhibitors and their downstream mechanisms specifically in CT-positive GBM.

## Required statements

### Ethics

All experiments were conducted with the approval of the Northwestern and Cleveland Clinic IBC committee.

### Contributions

D.T., S-Y.C, and J-P.K conceived the project. D.T, D.S., and Z.S performed all analyses and functional experiments. P.K, K.M, P.J provided patient samples and data. Manuscript writing – Original Draft, D.S and D.T.; Review & Editing, J-P.K., A.D., X.S., D.T., S.-Y.C., B.H., X.Y., R.W., M.W, Q.H., and D.S. Funding Acquisition, S.-Y.C. and D.T. All authors read and approved the final manuscript.

### Data Availability

No original code has been written for this manuscript. Any additional information required to analyze, or questions associated with the data will be made available by the lead contact or contacting the co-corresponding authors. No large datasets were created in this manuscript or new code. Patient data was provided deidentified in Table 1.

## Acknowledgements

The authors thank Dr. Justin Lathia for all his insight and the Northwestern University Feinberg School of Medicine Lurie Cancer Center Nervous System Tumor Bank. The results shown here are in whole or part based upon data generated by the TCGA Research Network: https://www.cancer.gov/tcga.

