## Supplemental Figures for "Telomere dysfunction in drug resistant glioblastoma can be therapeutically targeted with the nuclear import-export inhibitor Selinexor"

**Figures S1-S3**

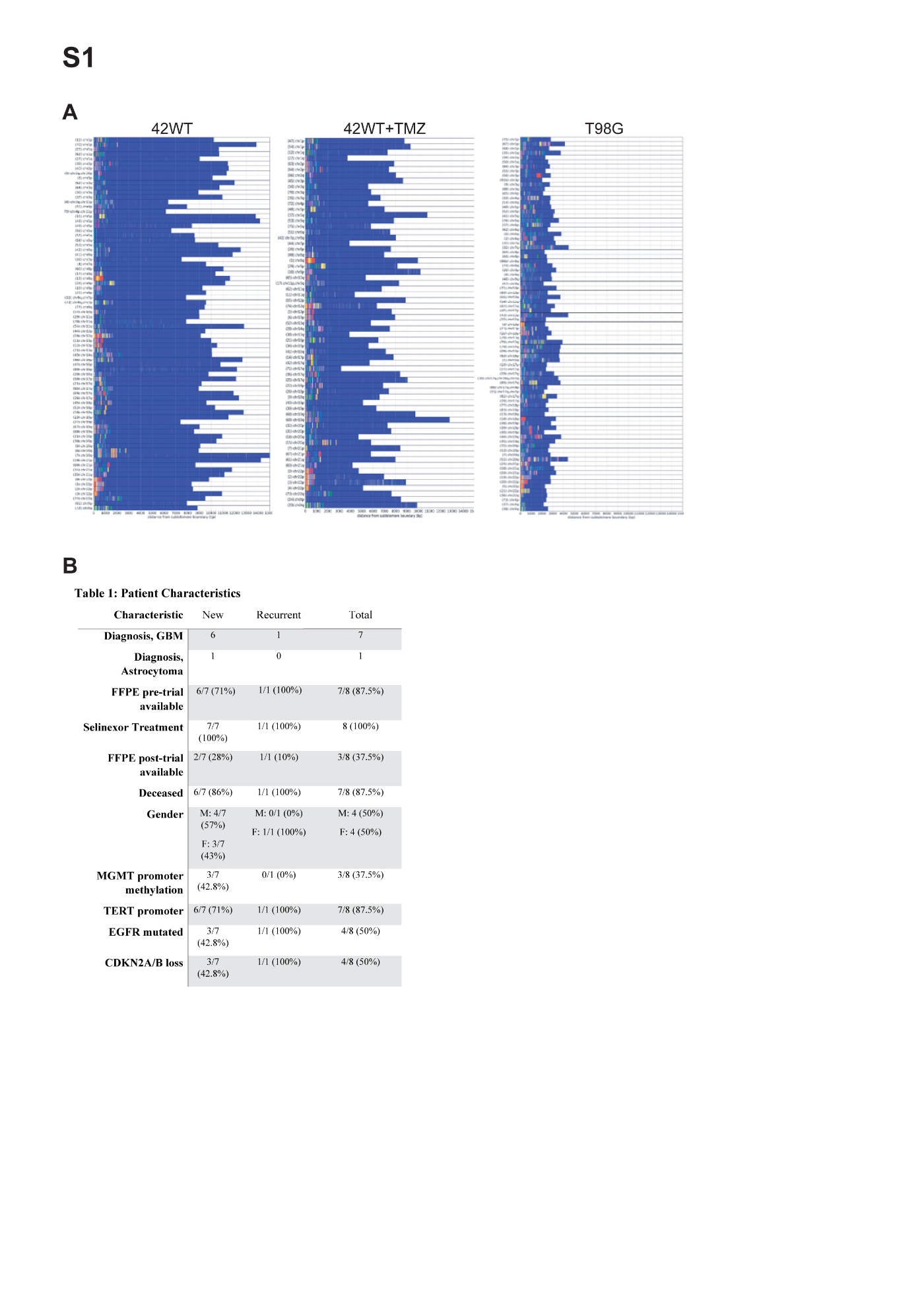

**Supplementary Figure 1. Genomic mutation distribution and telomere length analysis in GBM cells.** (**A**) PacBio HiFi sequencing for telomere length analysis in 42WT, 42WT treated with 200 µM TMZ for 72 hr, and T98G cells without treatment. (**B**) Table of patient characteristics for GBM patients in the XPORT-GBM-029 trial.

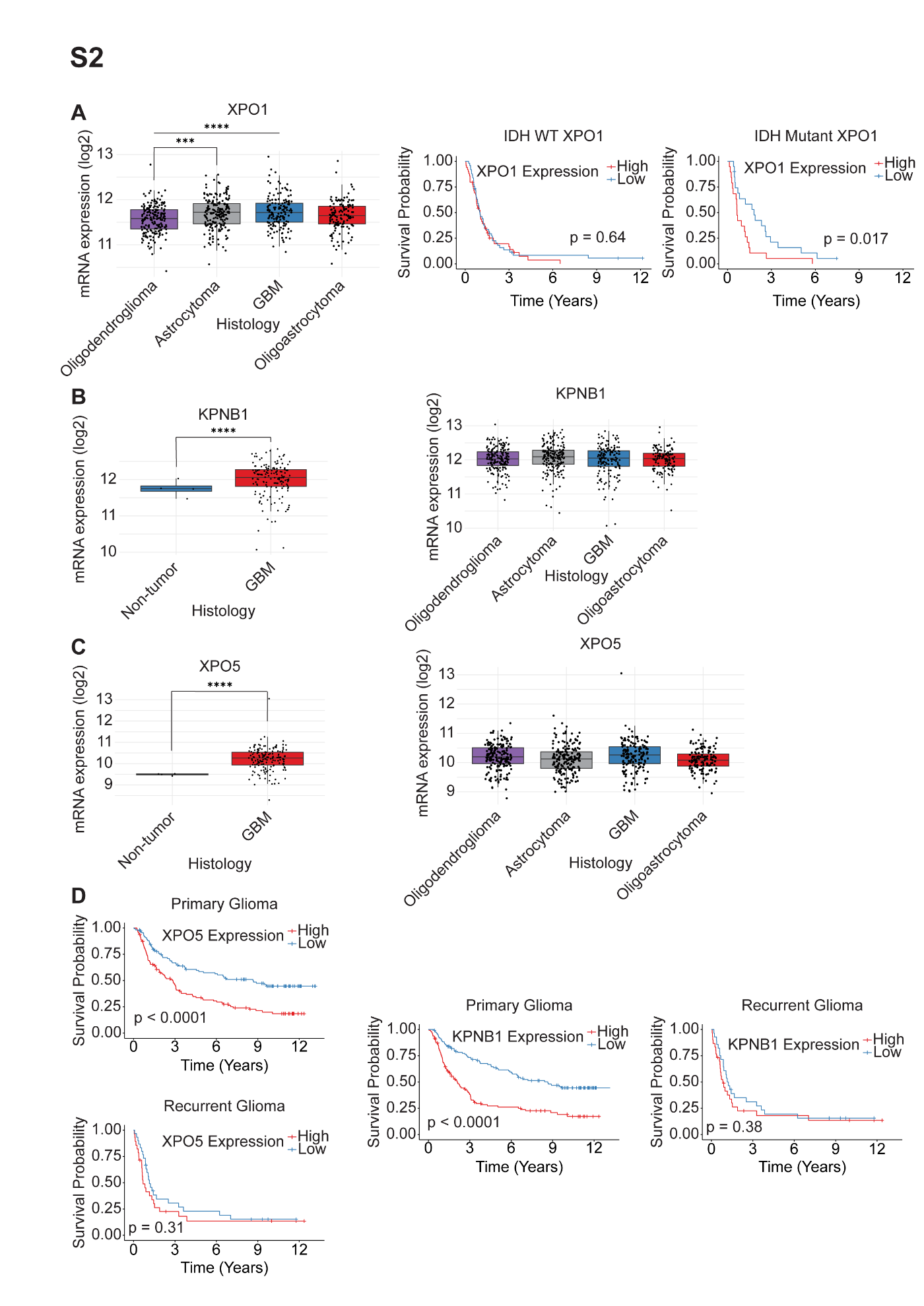

**Supplementary Figure 2. Expression of nuclear import-export receptors in GBM.** (**A**) mRNA expression of XPO1 in GBM versus LGG cells from the TCGA dataset, t-test. Kaplan-Meier plots for IDH wildtype and mutant glioma delineated on XPO1 expression from the CGGA dataset.^53^ (**B**) mRNA expression of KPNB1 in GBM versus LGG cells from the TCGA dataset, t-test. mRNA expression of KPNB1 in non-tumor versus GBM cancer cells from the TCGA dataset, t-test. (**C**) mRNA expression of XPO5 in GBM versus LGG cells from the TCGA dataset, t-test. mRNA expression of XPO5 in non-tumor versus GBM cancer cells from the TCGA dataset, t-test. (**D**) Kaplan-Meier plots for primary and recurrent glioma delineated on XPO5 expression from the CGGA dataset. Kaplan-Meier plots for primary and recurrent glioma delineated on KPNB1 expression from the CGGA dataset. ****P* < 0.0005 and *****P* < 0.0001.

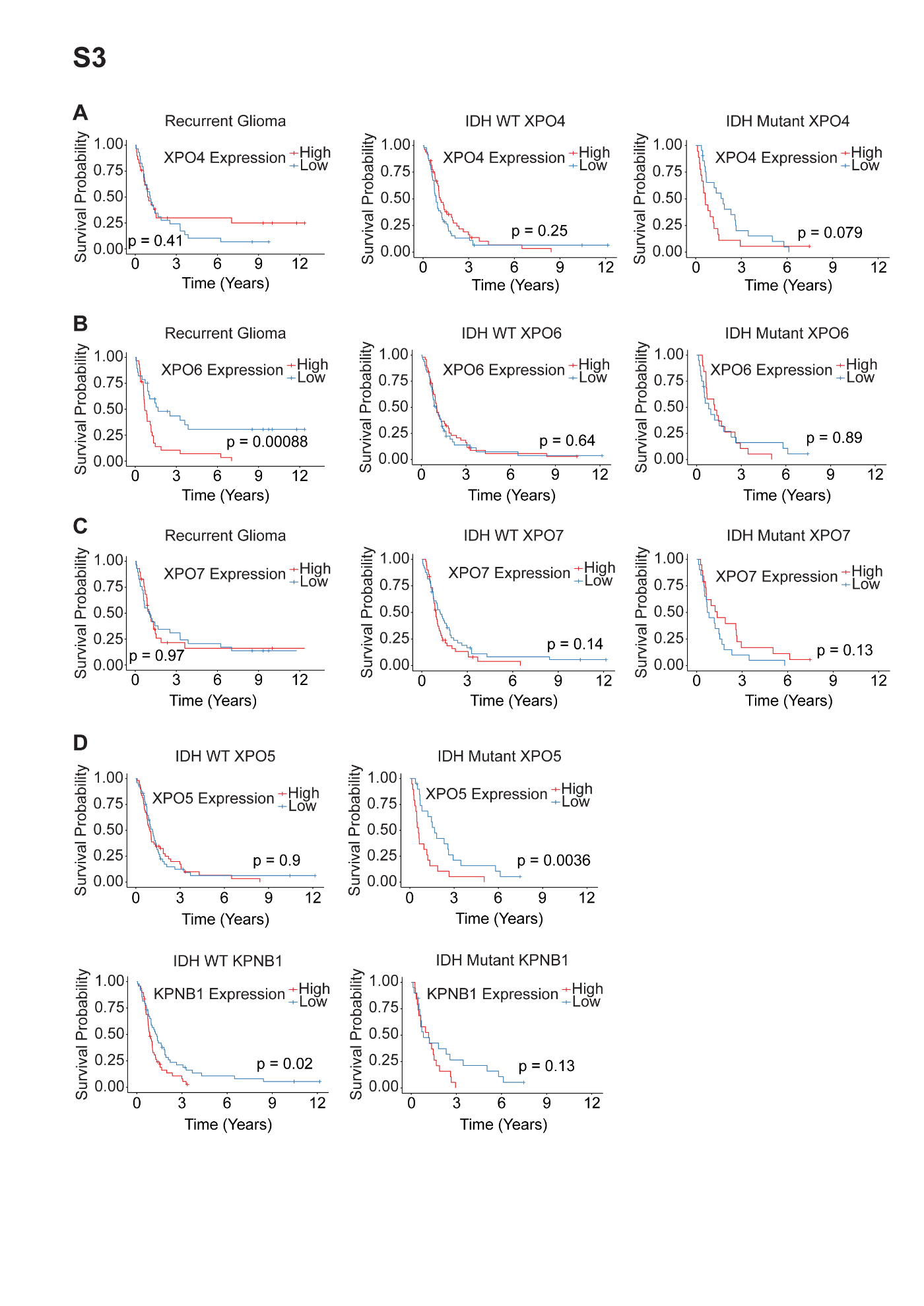

**Supplementary Figure 3. Nuclear import-export receptor expression-based survival analysis in glioma.** (**A**) Kaplan-Meier plots for recurrent glioma delineated on XPO4 expression from the CGGA dataset.^53^ Kaplan-Meier plots for IDH wildtype and mutant glioma delineated on XPO4 expression from the CGGA dataset (**B**) Kaplan-Meier plots for recurrent glioma delineated on XPO6 expression from the CGGA dataset. Kaplan-Meier plots for IDH wildtype and mutant glioma delineated on XPO6 expression from the CGGA dataset (**C**) Kaplan-Meier plots for recurrent glioma delineated on XPO7 expression from the CGGA dataset. Kaplan-Meier plots for IDH wildtype and mutant glioma delineated on XPO7 expression from the CGGA dataset (**D**) Kaplan-Meier plots for IDH wildtype and mutant glioma delineated on XPO5 expression from the CGGA dataset. Kaplan-Meier plots for IDH wildtype and mutant glioma delineated on KPNB1 expression from the CGGA dataset.
